# Evaluation of Anti-ulcer Activity of 80% Methanol Extract and Solvent Fractions of *Guizotia abyssinica* (L.F.) Cass (Asteraceae) seeds in rodents

**DOI:** 10.64898/2026.12.01.770651

**Authors:** Zerihun Asfaw, Getinet Nibret, Bantayehu Addis Tegegne, Wubetu Yihunie Belay, Demis Getachew, Abebe Dagne

## Abstract

*Guizotia abyssinica* seeds are used by Ethiopian traditional healers and communities for the treatment of gastric ulcers and gastritis. Therefore, the aim of this study was to evaluate the antiulcer activity of hydromethanolic extract and solvent fractions of *Guizotia abyssinica* seeds in rodents. The seeds were extracted with 80% hydromethanol, and then sequentially fractionated with n-hexane, ethyl acetate and water. The antiulcer activity of the crude extract was evaluated in pylorus ligation, ethanol and indomethacin-induced ulcer models and only the solvent fractions of the extract were evaluated in the ethanol-induced ulcer model. In pylorus ligation model, a single dose significantly reduced gastric secretion volume and total acidity (p < 0.05) and ulcer score and index (p < 0.01), which resulted in 32.25% ulcer reduction. Repeated dosing significantly decreased the ulcer number, score and index at 100 and 200 mg/kg, with the greatest protection at 400 mg/kg (41.50% reduction, p < 0.001). Secretion and acidity were reduced and pH was increased. In the ethanol model, single dose of 200 and 400 mg/kg significantly reduced all the parameters of ulcer (p < 0.001) and repeated dosing further improved gastroprotection. The ethyl acetate fraction exhibited significant activity at all doses and the aqueous fraction at 400 mg/kg showed the highest protection (63.8%). In the indomethacin model 400mg/kg significantly reduced ulcer score and index (p < 0.001) and afforded 57.74 % protection. The crude extract and solvent fractions showed promising antiulcer activity with scientific validation for its traditional use.

## 1. Introduction

Peptic ulcer disease (PUD) is a common gastrointestinal disease that is defined by a break in the mucosal surface greater than 3–5 mm in diameter, which extends through the muscularis mucosae into the submucosa and is more extensive than superficial erosions (Beiranvand, 2022, Tadesse et al., 2022). PUD is a condition that can involve gastric ulcers as well as duodenal ulcers, and is caused by a disturbance in the balance between aggressive factors like gastric acid, pepsin, Helicobacter pylori, NSAIDs, alcohol, smoking, and corticosteroids, and protective factors to the mucosa, adequate mucosal blood flow, nitric oxide, prostaglandin E2, and adequate secretion of mucus and bicarbonate (Lakshmanan et al., 2022).

PUD has been known since antiquity, and imposes a significant burden on the global population, affecting over 10% of the world’s population, with a lifetime incidence of 5-10% and an annual incidence of 0.1-0.3% (Cui et al., 2025). According to the Global Burden of Disease data, the number of prevalent cases had increased from 6.43 million in 1990 to 8.1 million in 2019 (Xie et al., 2022). The most severe complications are haemorrhage, with a 30-day mortality rate of nearly 7.7% (Perehodov et al., 2024). The burden is higher in developing countries, where prevalence can be as high as 70%, than in developed countries (up to 40%) (Ren et al., 2022). The incidence of morbidity and mortality due to perforated ulcers in sub-Saharan Africa is quite variable between countries; in Ethiopia, the mortality rate from perforated ulcers is relatively low (4.3 %) and this can be attributed to other risk factors in the region, including increasing age (Shatri and Niilonga, 2023).

NSAIDs are injurious in two ways; systemically by inhibiting prostaglandin synthesis via the COX-1 pathway, and directly to the epithelium by causing epithelial cell toxicity (Ko et al., 2025). Stress-related ulceration is due to cortisol-induced inhibition of arachidonic acid metabolism, which disrupts mucosal defenses (Bhandari, 2023). On a clinical level, PUD usually presents non-specifically, making it difficult to differentiate from functional dyspepsia, its most common presentation being epigastric pain, which occurs shortly after eating in gastric ulcers and 2 to 3 hours after eating in duodenal ulcers (Khan et al., 2023, Ali et al., 2022). H. pylori diagnosis is based on the clinical history and requires either invasive (endoscopic biopsy, rapid urease test) or non-invasive (urea breath test, stool antigen test) techniques for the detection of H. pylori (Sousa et al., 2023). Current management includes triple or quadruple antibiotic therapy with proton pump inhibitors for eradication of H. pylori (85–90% eradication), and careful use of NSAIDs and use of mucosal-protective agents in high-risk patients (Shih et al., 2023, Chey et al., 2024). But existing drugs are not effective in curing the condition. Another disadvantage of these drugs is the increased risk for antibiotic resistance, disturbance of normal gut flora, and side effects like bronchospasm, vomiting, intestinal obstruction, constipation, respiratory depression, and dependency, all of which decrease the efficacy and availability of treatment, especially in a resource-poor environment (Dayore, 2024, Mustefa et al., 2023). These drawbacks emphasize the need for the development of new safe anti-secretory/acid-neutralising agents which are readily available and have been attracting increasing interest in natural products as a new class of anti-secretory/acid-neutralising agents.

In Ethiopia, medicinal plants are widely used by about 80% of the population, and have important benefits in terms of improved safety profiles, affordability, and accessibility (Dayore, 2024). Many Ethiopian medicinal plants, such as species from Croton, Solanum, Rumex, Cordia, and so on, have been found to have antiulcer activity due to the presence of bioactive secondary metabolites like flavonoids, tannins, and saponins (Abebaw et al., 2017). Guizotia abyssinica (Asteraceae), popularly called ‘nug’, is an Ethiopian oilseed crop extensively grown and is known to have antioxidant, antibacterial, antidiabetic, and anti-inflammatory effects (Namdev et al., 2026, Langkuk et al., 2024). In traditional medicine, it is used as a remedy for gastric ulcers, gastritis, and stomachaches (Alemu et al., 2024), which has not been scientifically validated. Hence, this experimental study is designed to scientifically substantiate the ethnobotanical use of *G. abyssinica* for antiulcer activity in rodents. The results give scientific understanding regarding the antiulcer effect and safety of this medicinal plant and may inspire further research on the development of antiulcer drugs using plants, providing an alternative approach to overcome the limitations of conventional drugs.

## 2. Methods

### 2.1. Plant material collection and authentication

The seeds of *G. abyssinica* were purchased from Kidane Mihret (Kebele 03, Banja Woreda, Injibara), located in the Amhara Regional State, Ethiopia (435 km from Addis Ababa). The botanical identification and authentication of the plant material was carried out by Dr. Aemiro Mekonen of the Department of Biology, College of Natural and Computational Sciences, Injibara University. A voucher specimen (No. 205/02/2025) was deposited in the Herbarium of Injibara University for future reference.

### 2.2. Plant Preparation and Extraction

The seeds were washed well in distilled water, dried at room temperature, mechanically powdered and stored in airtight containers (Beyna et al., 2024). Extraction was carried out with 1kg of fine *G. abyssinica* seed powder in 80% methanol at 10:1 (dry weight to solvent weight) ratio (Firehun and Nedi, 2023a). A cold maceration method was used by macerating the sample in the solvent in a conical flask with the occasional manual shaking and stirring for three days. The mixture after 3 days was filtered through a fine muslin and then Whatman No.1 filter paper. This resulted in a residue that was re-extracted twice over an additional 6 days with fresh solvent. All the filtrates were pooled and evaporated to dryness under reduced pressure by rotary evaporator (40°C, 60 rpm). The rest of the filtrate was then frozen in refrigerator overnight and dried in an oven at 40°C till constant dry weight. Lastly, the dry extract was kept at 4℃ until further use. The percentage yield of the extract was calculated using the following formula (w/w %) (Abbas et al., 2021).

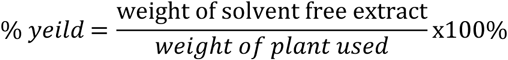

### 2.3. Solvent Fractionation

The crude hydromethanolic extract was further fractionated by solvent–solvent partitioning in a separatory funnel. Solvents used in fractionation were n-hexane, ethyl acetate and distilled water in increasing order of polarity. The hydromethanolic extract was suspended in 300 mL of distilled water at the ratio of 1:5 w/V, and was gently agitated in a separatory funnel until it was completely dissolved (Firehun and Nedi, 2023a). Thereafter, an equal volume of n-hexane (300 mL) was added and the mixture was gently shaken and left to settle until the phases were completely separated. The n-hexane fraction was collected, and then the remaining aqueous residue was extracted with an equal volume (300 mL) of ethyl acetate and shaken vigorously. The upper ethyl acetate phase was recovered and dried to give sample using rotary evaporator (60 rpm, 40°C), the aqueous phase was drained into receiving flask. The extraction was carried out two times for n-hexane and ethyl acetate. The remaining aqueous residue was then freeze dried at night and then dried in the oven to get the final aqueous fraction. Lastly, the percentage yield for each fraction was determined and the extracts were kept in a refrigerator at 4 °C for further evaluation (Adane et al., 2021b)

### 2.4. . Phytochemical Screening

Preliminary qualitative phytochemical screening tests of secondary metabolites were conducted for both crude extract and solvent fractions of the seeds of *G. abyssinica* using standard test guidelines and procedures (Langkuk et al., 2024).

**Test for Phenolic Compounds (Ferric Chloride Test**): A few drops of the extract or fraction were dissolved in distilled water and a few drops of neutral 5% ferric chloride solution was added to it. The formation of blue-black colour meant presence of phenols.

**Test for Alkaloids (Wagner’s Test)**: A small amount of the extract/fraction was stirred in some few mL of dilute HCl, filtered. Carefully, 1-2 drops of Wagner’s reagent were added to a few milliliters of this filtrate. A reddish brown precipitate was formed, which was tested for the presence of alkaloids.

**Test for Glycosides (Keller-Kiliani Test)**: 2 mL of crude extract or fraction was mixed with 2 mL of glacial acetic acid and one drop of ferric chloride solution was added to each mixture. This mixture was then carefully placed in a test tube that contains 1 mL of concentrated H_2_SO_4_. A brown ring was observed at the interface, so this showed the presence of glycosides.

**Test for Steroids (Salkowski Test)**: 1 mL of the extract or fraction solution was dissolved in 10 mL of chloroform followed by the slow addition of an equal volume of concentrated H_2_SO_4_ down the side of the test tube. The upper layer was red and the sulfuric acid layer was yellow with green fluorescence when it was a positive result.

**Test for Flavonoids (Alkaline Reagent Test**): Two millilitres of a 2% NaOH solution was added to a 1 mL aliquot of the extract or fraction solution and the mixture was intensely yellow in colour. Then, a few drops of dilute HCl were added. The appearance of colorless solution after the addition of acid revealed the presence of flavonoids.

**Test for Tannins**: 4 mL of 10% NaOH was added to the plant extract or fraction solution and shaken well. The presence of tannins was indicated by the formation of an emulsion.

**Test for Terpenoids**: 2 mL of chloroform were added to 0.5 g of each extract and carefully 3 mL of concentrated H _2_SO_4_ was placed on top. The presence of terpenoids was indicated by the appearance of a reddish-brown coloration at the interface.

**Test for Saponins**: Five (5 mL) of the extract or fraction solution were added to 20 mL of distilled water in a graduated cylinder and shaken vigorously for 15 minutes. The persistent foam formed suggested the presence of saponins.

**Test for Anthraquinones**: 3 mL of the aqueous extract was shaken with 3 mL of benzene and then filtered. A few milliliters of this filtrate were then treated with 10 mL of 10% ammonia solution which was shaken for 30 seconds. When the solution turned pink, violet or red, the presence of anthraquinones were indicated.

### 2.5. Oral Acute toxicity tests

The acute oral toxicity of the crude extract was assessed using the OECD Guideline 425: limit test (Zarei et al., 2023). Five healthy (non-pregnant) female Swiss albino mice of 10-12 weeks age and 20-30 g were acclimatized under laboratory condition for one week prior to the experiment. The animals were fasted overnight prior to and 4 hours following dosing. The crude extract was initially administered to one mouse by oral gavage (10 mL/kg body weight) and was a single dose of 2000 mg/kg of body weight. Every 4 hours for the first 4 hours, and every 24 hours thereafter, the animal was monitored for signs of toxicity such as behavior, locomotor activity, food intake, salivation, lacrimation, piloerection, tremors, convulsions, diarrhea and mortality. No evidence of toxicity was seen, and thus, the remaining four mice were treated with the same dose. All animals were monitored daily for 14 days for delayed signs of toxicity and mortality (Abubakar et al., 2024).

### 2.6. Grouping and Dosing of Animals

The anti-ulcer activity of a hydromethanolic extract of *G. abyssinica* seeds was tested in three experimental ulcer models viz., pyloric ligation induced ulcer, indomethacin induced ulcer and absolute ethanol induced ulcer. All the rodents were acclimatized in the laboratory for 1 week and then starved for 24 hours before the experiments were started. The animals were allocated to either of three groups of six randomly. The extract was administered orally to test groups at graded doses (100, 200 and 400 mg/kg). Negative control groups were given the vehicle only and positive control groups were given the standard reference drugs. That is, the pylorus ligation model was treated with omeprazole (20 mg/kg) and the absolute ethanol and indomethacin models were treated with misoprostol (5 µg/kg) (Tessema Desta et al., 2022, Adane et al., 2021a).

### 2.7. Pylorus ligation-induced ulcer model

Both single dose and repeated-daily dose studies used the Shay rat model with some modifications from previous studies (Firehun and Nedi, 2023b). Thirty Sprague Dawley rats (180-220 g) were randomly allocated to 5 groups (n = 6 rats per group) for each study. Group 1 (Negative Control) was treated with distilled water (DW, 10 mL/kg). Groups 2, 3, and 4 were treated with 100 mg/kg, 200 mg/kg, and 400 mg/kg of the crude extract, respectively. Group 5 (Reference Standard) was administered omeprazole (20 mg/kg).

The animals in the single dose study were given only one dose. The repeated dose study was carried out orally by oral gavage for 10 days daily in the morning. For both studies, the rats were starved for 24 h before surgery and, in the repeated-dose study, the rats were also deprived of water for the last 4 h. Animals were anaesthetized with ketamine (50 mg/kg, IP) and diazepam (5 mg/kg, IP) and pylorus was ligated 1 h after the last treatment. The abdomen was opened and the pyloric part of the stomach was carefully drawn out and tied off without causing any traction on the pylorus or injury to its blood supply (Belayneh et al., 2021). The stomach was carefully placed back in its original position and the abdominal wall was closed with interrupted sutures with Meri silk no. 2(0) round. The rats were anesthetized with an overdose of ketamine after four hours from the time of ligation. The abdominal was reopened and the cardiac end of each stomach was dissected and the stomach contents placed in a centrifuge tube. The gastric juice was centrifuged at 2000 rpm for 10 min. The volume of the supernatant that was formed was measured and its pH was measured with a digital pH meter to calculate total acidity. The stomach was washed with normal saline and clean water and labeled and fixed in 10 % phosphate buffered formalin. The tissues were then assessed for lesions using a hand lens at 10X magnification and the following parameters were calculated: ulcer number, ulcer score and ulcer index (Adinortey et al., 2013).

### 2.8. Ethanol-Induced Ulcer Model

In each study, 30 Swiss albinos of either sex, weighing between 20 and 30 g, were randomly assigned to five groups (n = 6). Thirty Swiss albino mice of either sex (20-30 g) were randomly divided into 5 groups (n = 6) for each study to assess both single dose and repeated daily dose. Groups 1 (negative control) received DW (10 mL/kg), groups 2, 3, 4 (treated groups) received 100, 200 and 400 mg/kg of the crude extract, and group 5 (standard) received misoprostol (5 µg/kg).In the single dose study, the animals were fasted for 24 h and then given a single dose. In the repeated-dose study, animals were orally gavaged once a day in the morning for 10 days (Abebaw et al., 2017) followed by a 24-hour fast the day before the last dose on day 10. In both protocols, absolute ethanol (99.9 v/v, 1 mL /200 g p.o.) was given 1 h after the last pretreatment to cause gastric ulceration. The mice were anesthetized by an overdose of ketamine (200 mg/kg, IP) after one hour of ethanol administration. Their stomachs were removed, opened along greater curvature and washed with normal saline and clean water. The gastric mucosa from each animal was labeled and stored in 10 % phosphate-buffered formalin. All mucosal ulcerations were scored by visual examination of severity using a 10 times hand lens, which was done at random. The severity of the ulcer was graded from 0 to 3 and the numbers, ulcer index and percent protection were calculated (Sistani Karampour et al., 2019).

### 2.9. Indomethacin-Induced Ulcer Model (Repeated-Daily Dose)

Thirty Swiss albino mice (20–30 g) of either sex were randomly divided into five groups (n = 6) and treated in the same manner as the ethanol-induced ulcer model. The animals were gavaged orally once a day in the morning with either DW (10 mL/kg body wt), one of three gradually increased doses of *G. abyssinica* seed crude extract (100, 200 or 400 mg/kg body wt) or misoprostol (5 μ g/kg body wt) for five days. The mice were starved for 24 h, allowed water ad libitum, before the 5th day of administration. Each fasted mouse received a single dose of indomethacin (18 mg/kg) one hour after the last treatment to cause ulcers. Six hours after indomethacin administration, the mice were euthanized with an overdose of ketamine (200 mg/kg, IP). Their stomachs were removed and slit along the greater curvature and washed with saline and distilled water. Following labeling, lesions were assessed with the aid of 10× magnifier. The ulcer scores, ulcer number and ulcer index were assessed and tallied as described in the previous models (Tahir et al., 2022).

### 2.10. Effects of Solvent Fractions (Repeated-Daily Dose)

After anti-ulcer evaluation of crude extracts, the model which showed the highest percentage of ulcer protection was used for investigation of effects of the solvent fractions as per the literature (Andargie et al., 2022). The ethanol-induced ulcer model was selected for the fraction study as the hydromethanolic extract of *G. abyssinica* seed proved to be more effective in protecting the ulcer. Sixty-six Swiss albino mice (20–30 g) of either sex were randomly divided into eleven groups (n = 6). Animals were pretreated daily for 10 days in the morning as below: Group 1 (Negative Control) was treated with DW (10 mL/kg). Groups 2, 3, and 4 were pretreated with 100, 200, and 400 mg/kg of the aqueous fraction, respectively. Groups 5, 6 and 7 were pretreated with 100, 200 and 400 mg/kg of the ethyl acetate fraction, respectively. Groups 8, 9, and 10 were pretreated with 100, 200, and 400 mg/kg of the n-hexane fraction, respectively. Group 11 (Positive Control) were treated with misoprostol (5 µg/kg). The mice were deprived of food for 24 h, only giving water before the 10th day of treatment. On day 10, one hour after the last pretreatment, gastric ulcers were induced by giving each mouse absolute ethanol (99.9 % v/v}, 1mL /200 g). Animals were killed an hour later after receiving an overdose of ketamine (200 mg/kg IP). They were dissected and their stomachs opened along the greater curvature. Last, ulcer number, ulcer score, ulcer index and ulcer percentage of inhibition were evaluated and added up as earlier mentioned (Kunanusorn et al., 2025).

### 2.10. Parameters for Evaluation of Antiulcer Activity

#### 2.10.1. Macroscopic Evaluation of Stomach

Their stomachs were removed, cut along the greater curvature, washed with normal saline and purified water and labeled. Each animal’s mucosal tissue was washed in and rinsed with 10 % phosphate buffered formalin and then fixed in the buffer. The gastric lesions were studied with a 10 times hand lens and the ulcers were counted and scored by the method of Kulkarni. Gross mucosal appearance was scored based on the following severity scale: 0 = normal coloring, 0.5 = red coloration, 1 = spot ulcers, 1.5 = hemorrhagic streaks, 2 = deep ulcers, and 3 = perforations. The average ulcer score (US) was taken as the average of the individual scores in each group. Overall ulcer index (UI) was then calculated as follows (Nizardo et al., 2020): US = (Sum of severity scores of all animals in a group)/(Number of animals in a group) UI = UN+US+(UP×10^-1^)

Where UI; Ulcer Index; UN; Average number of ulcers per animal; US; Average number severity scores; UP; Percentage of animals with ulcers (US ≥0.5). The percentage inhibition of ulceration was calculated as follows: % Inhibition of ulceration = (UI control-UI test) / (UI control) ×100%

#### 2.10.2. Determination of Volume of Gastric Secretion, pH and Total Acidity

After euthanizing the animals, the abdomen was opened and the stomach cut open along the greater curvature. The contents of the stomach were collected into a glass tube, and the amount of supernatant collected from each animal was measured after centrifugation of the sample at 2000 rpm for 10 minutes. An aliquot of the supernatant of gastric juice was used for determining the pH. The pH meter was calibrated with standard buffer solutions (pH 4 and 7) according to Tan’s method (Gundamaraju et al., 2014). For determining total acidity, an aliquot of gastric juice was mixed with 9 mL of distilled water and two drops of phenolphthalein indicator were added. Further titration was done with 0.01 N NaOH until a pale pink color was achieved. The total acidity in mEq/L was calculated using the formula described by Tan (Zakaria et al., 2015):

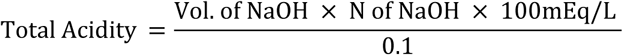

### 2.11. Data Analysis

SPSS (Statistical Package for the Social Sciences) version 25 was used for data entry, coding, cleaning and analysis of results. Results were expressed as the mean ± SEM for each parameter. The statistical differences were determined by one-way ANOVA (Analysis of Variance) and Tukey’s post hoc test. A p-value of less than 0.05 was considered statistically significant.

## 3. Results

### 3.1. Percentage Yields of Crude Extract and Solvent Fractions

Crude hydro-methanol extract yield was 12% (w/w) from 1000 g of *G. abyssinica* seed powder (120 g). For subsequent partitioning, 60 g of the crude extract was treated with n-hexane, ethyl acetate, and distilled water. The yield of the n-hexane, ethyl acetate and aqueous fractions was found to be 10%, 36.67%, and 48.33%, respectively. The overall yields of the crude extract and the solvent fractions are given in Table 1.

**Table 1:** Percentage yields of crude extract and solvent fractions.

| **Extract** | **Yeild** | **Percentage yeild** |
|---|---|---|
| **Crude extract** | 120 g/1000 g | 12% |
| **n-hexane fraction** | 6.3 g/60 g | 10% |
| **Ethyl acetate fraction** | 23.2 g/60 g | 36.67% |
| **Aqueous fraction** | 30.5 g/60 g | 48.33% |

### 3.2. Preliminary Phytochemical Screening

The crude extract of *G. abyssinica* seeds was found to produce positive response in preliminary phytochemical screening analysis for alkaloids, flavonoids, glycosides, phenols, steroids, saponins, tannins and terpenoids. The results of screening of the crude extract and its solvent fractions (aqueous, ethyl acetate and n-hexane) are summarized in Table 2.

**Table 2:** Phytochemical screening of *G. abyssinica* seeds crude extract and solvent fractions.

| **Phytochemical** | **Test** | **Crude extract** | **Aqueous Fraction** | **Ethyl Acetate Fraction** | **n-hexane** |
|---|---|---|---|---|---|
| **Phenols** | Ferric chloride test | + | + | + | + |
| **Alkaloids** | Wagner test | + | + | + | + |
| **Glycosides** | Keller-Killian test | + | + | + | - |
| **Plant Steroids** | Salkowski’s Test | + | - | - | + |
| **Flavonoids** | Alkaline reagent test | + | + | + | - |
| **Tannins** | NaOH test | + | - | + | - |
| **Terpenoids** | Salkowski test | + | + | + | + |
| **Saponins** | Forth test | + | + | + | - |
| **Anthraquinones** | Bontrager’s test | - | - | - | - |

Symbol indicates (+), presence of the constituent; (-); absence of the constituent

### 3.3. Acute Oral Toxicity Study

Acute oral toxicity of the five female mice was carried out according to the OECD 425 guidelines (Zarei et al., 2023). The study showed that there was no mortality at the limit dose of 2000 mg/kg of *G. abyssinica* crud extract in both 24 h and 14 d after dosing. Furthermore, physical, neurological and behavioral examinations did not show evidence of acute toxicity.

### 3.4. Effect of *G. abyssinica* Extract on Pylorus Ligation-Induced Ulcer

#### 3.4.1. Single dose

The effect of cytoprotection of the *G. abyssinica* hydromethanolic seed extract was tested in pylorus-ligated rats. In the negative control group, the pylorus was ligated and resulted in the accumulation of 4.30 ± 0.22 mL of gastric secretions with a pH 1.90 ± 0.28 and a total acidity 51.37 ± 0.69 mEq/L. The single doses of the extract (100 and 200 mg/kg) did not significantly inhibit (p > 0.05) gastric secretion, total acidity, number of ulcers, ulcer score (US) and ulcer index (UI) when compared with negative control. At these lower doses of 100 and 200 mg/kg, the gastric pH was altered to 2.73 ± 0.27 (p > 0.05) and 3.97 ± 0.38 (p < 0.05), respectively. On the other hand, the dose of 400 mg/kg showed significant gastro protection activity. It significantly reduced the US (p < 0.05), UI (p < 0.001), gastric volume (p < 0.01), and total acidity to 19.66 ± 1.01 mEq/L (p < 0.01), while significantly increasing the gastric pH to 4.20 ± 0.41 (p = 0.001) relative to the negative control. Similarly, the positive control, omeprazole (OMP, 20 mg/kg), significantly reduced the US (p < 0.001), UI (p < 0.001), gastric volume (p < 0.001), and total acidity to 18.82 ± 1.14 mEq/L (p < 0.001), while elevating the pH to 5.00 ± 0.18 (p = 0.001). Finally, the percentage decrease in UI in the extract dose was dose dependent with 100, 200, 400 mg/kg extract doses showing 27.61%, 32.25%, 37.93% and 62.51% decrease, respectively in UI for OMP 20 mg/kg (Table 3).

**Table 3:** Effects of single dose Hydromethanolic Extract of *G. abyssinica* seeds on pylorus ligation-induced ulcer.

| **Groups** | **VoGJ** | **pH** | **TA** | **UN** | **US** | **% Inhibition of US** | **UI** | **% Inhibition of UI** |
|---|---|---|---|---|---|---|---|---|
| **DW 10 mL/kg** | 4.30± 0.22 | 1.90 ± 0. 28 | 51.37± 0. 69 | 5.00 ± 0. 08 | 5.12± 0. 31 | - | 15.50± 0. 43 | - |
| **GA 100 mg/kg** | 4.18± 0.15 | 2.73 ± 0. 27 | 47.21± 2.67 | 4.50 ± 0. 43 | 4.50± 0. 43 | 12.10% | 11.22± 0. 36 | 27.61% |
| **GA 200 mg/kg** | 3.02± 0.25 | 3.97± 0. 38<sup>a1</sup> | 44.40± 2.70 | 2.67± 0.56 | 4.00± 0.36 | 21.87% | 10.50± 0. 53 | 32.25% |
| **GA 400 mg/kg** | 2.15± 0.17<sup>a2</sup> | 4.20± 0. 41<sup>a3</sup> | 19.66± 1.01<sup>a2b3c3</sup> | 1.50± 0.43<sup>a1b3</sup> | 2.67 ± 0.42<sup>a1b1</sup> | 47.85% | 9.62± 0. 45<sup>a2e3</sup> | 37.93% |
| **Omp 20 mg/kg** | 1.83± 0.22<sup>a2b1</sup> | 5.00± 0.18<sup>a3b1</sup> | 18.82± 1.14<sup>a3b3c3</sup> | 0.67± 0.33<sup>a3b3c1</sup> | 1.33± 0.49<sup>a3b3c3</sup> | 74.04% | 5.81± 0.86<sup>a3b3c3d2</sup> | 62.51% |

Each value represents mean ± SEM; n=6; <sup>a</sup>compare to negative control; <sup>b</sup>compare to 100 mg/kg; <sup>c</sup>compare to 200 mg/kg; <sup>d</sup>compare to 400 mg/kg; <sup>e</sup>against standard (Omp20); <sup>1</sup>p<0.05, <sup>2</sup>p<0.01, <sup>3</sup>p<0.001; Omp: Omeprazole, SEM: standard error of the mean, GA: *Guizotia abyssinica*, UN = ulcer number, US=Ulcer Score, UI = Ulcer Index, PH = gastric PH, VoGJ = volume of gastric juice, TA = total acidity.

#### 3.4.2. Repeated-daily dose study

The study on repeated daily administration was conducted for 10 days in pylorus-ligation induced ulcer model and all doses of *G. abyssinica* hydromethanolic seed extract significantly decreased the volume of gastric secretion and total acidity, but significantly enhanced the gastric pH when compared with negative control. Specifically, gastric pH was elevated to 3.96 ± 0.26 at 100 mg/kg (p < 0.05), 4.18 ± 0.35 at 200 mg/kg (p < 0.01), and 4.46 ± 0.38 at 400 mg/kg (p < 0.001), while the standard drug, omeprazole (OMP, 20 mg/kg), elevated the pH to 5.13 ± 0.17 (p = 0.001). In terms of anti-ulcer parameters, the crude extract at 100 mg/kg significantly decreased the number of ulcers, ulcer score (US) and ulcer index (UI) (p < 0.05), when compared with the negative control. At 200 mg/kg, the extract showed a highly significant reduction in ulcer number (p < 0.01), US (p < 0.01), and UI (p < 0.001), yielding percentage reductions of 54.93% for UN and 31.33% for US. When the ulcer index was compared with the repeated daily 100, 200 and 400 mg/kg doses of the crude extract, with a 10-day administration period, there were percentage reductions of 31.71% (p < 0.05), 36.19% (p < 0.001), and 41.50% (p < 0.001), respectively. Meanwhile, OMP (20 mg/kg) significantly enhanced gastric pH (p = 0.001), reduced both the volume of gastric secretion (p = 0.001) and total acidity (p = 0.001), and decreased the US (p = 0.001) and UI (p = 0.001; 66.45% reduction) compared to the negative control. To summarize, pyloric ligation was able to produce distinct gastric ulcerations, with pretreatment with *G. abyssinica* seed extract showing a dose-dependent protective effect against gastric damage (Table 4).

**Table 4:** Effects of repeated-daily dose Hydromethanolic Extract of *G. abyssinica* seeds on pylorus ligation-Induced Ulcer.

| **Groups** | **VoGJ** | **PH** | **TA** | **UN** | **US** | **% Inhibition of US** | **UI** | **% Inhibition of UI** |
|---|---|---|---|---|---|---|---|---|
| **DW 10 mL/kg** | 4.90± 0. 25 | 1.73± 0. 29 | 51.36± 0. 69 | 5.17± 0. 47 | 5.33± 0. 33 | - | 15.83± 0. 47 | - |
| **GA 100 mg/kg** | 3.58± 0. 38<sup>a1</sup> | 3.96± 0. 26<sup>a1</sup> | 43.08± 3.037<sup>a1</sup> | 4.33± 0. 33<sup>a1e1</sup> | 4.16± 0.30<sup>a1e1</sup> | 21.95% | 10.81± 0. 26<sup>a1e1</sup> | 31.71% |
| **GA 200 mg/kg** | 2.31± 0. 20<sup>a2</sup> | 4.18± 0.35<sup>a2</sup> | 41.06± 4.064<sup>a2e3e3</sup> | 2.33± 0. 42<sup>a3e1</sup> | 3.66± 0. 21<sup>a2 e3</sup> | 31.33% | 10.10± 0. 41<sup>a3 e3</sup> | 36.19% |
| **GA400 mg/kg** | 1.93± 0.18<sup>a3b2</sup> | 4.46± 0.38<sup>a3</sup> | 18.50± 0.63<sup>a3b3c3</sup> | 1.16± 0.30<sup>a3b3</sup> | 2.33± 0.21<sup>a3b2</sup> | 56.28% | 9.26± 0. 41<sup>a3 e3</sup> | 41.50% |
| **Omp 20 mg/kg** | 0.88± 0.20<sup>a3b3c2</sup> | 5.13± 0.17<sup>a3</sup> | 17.15± 0. 40<sup>a3b3c3</sup> | 0.50± 0.22<sup>a3b3 c1</sup> | 1.16 ± 0.47<sup>a3b3 c3</sup> | 78.23% | 5.31± 0.63<sup>a3b3c3</sup> | 66.45% |

Each value represents mean ± SEM; n = 6; <sup>a</sup>compare to negative control; <sup>b</sup>compare to 100 mg/kg; <sup>c</sup>compare to 200 mg/kg; <sup>d</sup>compare to 400 mg/kg; <sup>e</sup>against standard (Omp20); <sup>1</sup>p<0.05, <sup>2</sup>p<0.01, <sup>3</sup>p<0.001; Omp: Omeprazole, SEM: standard error of the mean, GA: Guizotia abyssinica, UN = ulcer number, US = Ulcer Score, UI = Ulcer Index, PH= gastric pH, VoGJ = volume of gastric juice, TA = total acidity.

### 3.5. Effect of *G. abyssinica* Extract on the Ethanol-Induced Ulcer

#### 3.5.1. Single dose

In the gastric ulcer model induced by ethanol, there was no significant reduction in the ulcer index (UI), ulcer number or ulcer score following the single dose of the crude extract at 100 mg/kg. The crude extract at doses of 200 mg/kg (p < 0.01) and 400 mg/kg (p < 0.001), and misoprostol (MP, 5 µg/kg; p < 0.001), showed significant decrease in these ulcer parameters. At 200 mg/kg, 400 mg/kg, and MP 5 µg/kg, the calculated UIs were 9.66 ± 0.51, 6.75 ± 0.92, and 6.50 ± 0.77, corresponding to percentage reductions of 46.30%, 62.47%, and 63.86%, respectively, compared to the negative control. On the other hand, the volume of gastric secretion, total acidity and gastric pH did not show any significant differences after pretreatment with all the single doses of the crude extract (100, 200, and 400 mg/kg). On the contrary, gastric pH and volume of gastric secretion were significantly elevated and total acidity was significantly decreased (p < 0.001), respectively, in the positive control (MP: 5 µg/kg) group compared to the negative control group. Based on this model, the percent inhibition showed that the crude extract at the doses of 200 and 400 mg/kg had significant gastroprotective activity. The highest ulcer healing activity was attained at the dose level of 400 mg/kg which was almost similar to the standard drug MP (Table 5).

**Table 5:** Effects of single dose of *G. abyssinica* seed extracts on ethanol-induced ulcer.

| **Groups** | **VoGJ** | **pH** | **TA** | **UN** | **US** | **% Inhibition of US** | **UI** | **% Inhibition of UI** |
|---|---|---|---|---|---|---|---|---|
| **DW 10 mL/kg** | 0.70 ± 0.057 | 1.86± 0. 23 | 20.33 ± 0. 78 | 5.00± 0. 25 | 4.66± 0. 42 | - | 17.99 ± 0.49 | - |
| **GA 100 mg/kg** | 0.65 ± 0. 61 | 2.78± 0. 21 | 19.16 ± 1.16 | 3.33± 0. 42<sup>a1</sup> | 3.16± 0. 54 | 32.18% | 12.45 ± 0.56 | 30.79% |
| **GA 200 mg/kg** | 0.61.± 0. 54 | 3.20± 0. 19 | 18.16 ± 0.19 | 3.33± 0. 49<sup>a1</sup> | 2.66± 0. 33<sup>a1</sup> | 42.91% | 9.66 ± 0.51<sup>a3</sup> | 46.30% |
| **GA400 mg/kg** | 0.48± 0.03 | 3.61± 0. 28 | 17.33± 0.53 | 1.66± 0.33<sup>a3b1</sup> | 0.66± 0.33<sup>a3b3c2</sup> | 85.83% | 6.75 ± 0. 92<sup>a3b2</sup> | 62.47% |
| **MP 5µg/kg** | 0.455 ± 0. 20<sup>a3b3c1</sup> | 4.93± 0.23<sup>a3b1</sup> | 15.70± 0.73<sup>a3b3c3</sup> | 0.50± 0.22<sup>a3b3c2</sup> | 0.50± 0.34<sup>a3b3c3</sup> | 89.27% | 6.50 ± 0. 77<sup>a3b3</sup> | 63.86% |

Each value represents mean ± SEM; n = 6; <sup>a</sup>compare to negative control; <sup>b</sup>compare to 100 mg/kg; <sup>c</sup>compare to 200 mg/kg; <sup>d</sup>compare to 400 mg/kg; <sup>e</sup>compare to MP 5µg/kg; <sup>1</sup>p<0.05, <sup>2</sup>p<0.01, <sup>3</sup>p<0.001; DW: distilled water,: MP: misoprostol 5 mg/kg, SEM: standard error of the mean.

#### 3.5.2. Repeated-daily dose study

Ethanol induced ulcer groups also showed significant decrease in ulcer number, score and ulcer index in the groups treated with the hydromethanolic extract at the doses of 100 mg/kg (p = 0.04), 200 mg/kg (p = 0.01), 400 mg/kg (p = 0.001), and MP 5 μg/kg (p = 0.001). The crude extract in a dose dependent manner reduced the UI by 33.65%, 50.53%, and 63.54% dose 100, 200, and 400 mg/kg respectively when compared to misoprostol (65.67%). Similarly, the percent reduction in the US was 31.05%, 41.40%, and 62.11% for the extract doses (100, 200, and 400 mg/kg, respectively) and 86.33% for misoprostol. In addition, pretreatment resulted in significant alterations in gastric secretory parameters. The higher dose of extracts (400 mg/kg) and misoprostol significantly decreased the gastric secretion volume and total acidity compared to the negative control (p = 0.001; Table 6), at the same time increasing the gastric pH (p < 0.001; Table 6).

**Table 6:** Effects of repeated- daily dose Hydromethanolic Extract of *G. abyssinica* seeds on Ethanol-Induced Ulcer.

| **Groups** | **VoGJ** | **pH** | **TA** | **UN** | **US** | **% Inhibition of US** | **UI** | **% Inhibition of UI** |
|---|---|---|---|---|---|---|---|---|
| **DW 10 mL/kg** | 0.66 ± 0. 55 | 1.93± 0. 20 | 20.33± 0. 147 | 5.16± 0. 30 | 4.83± 0. 40 | - | 17.83 ± 2.04 | - |
| **GA 100 mg/kg** | 0.60± 0. 51 | 2.85± 0. 18 | 17.15± 0.62 | 3.50± 0.34<sup>a1e3</sup> | 3.33± 0.55<sup>a1c3e3</sup> | 31.05% | 11.83 ± 0.62<sup>a1b2e3</sup> | 33.65% |
| **GA 200 mg/kg** | 0.53± 0.32 | 3.36± 0. 18 | 16.31± 0.16 | 3.50± 0. 42<sup>a1e3</sup> | 2.83± 0.30<sup>a3c3e3</sup> | 41.40% | 8.82 ± 0.47<sup>a3b2e3</sup> | 50.53% |
| **GA400 mg/kg** | 0.426 ± 0.08<sup>a3b3</sup> | 3.78± 0.25<sup>a3b1</sup> | 14.20± 0.16<sup>a3b3c3</sup> | 1.83± 0.30<sup>a3b1</sup> | 1.83± 0.30<sup>a3b3c3</sup> | 62.11% | 6.5 ± 0.84<sup>a3b3</sup> | 63.54% |
| **MP 5µg/kg** | 0.41± 0. 006<sup>a3b3c2</sup> | 5.20± 0. 18<sup>a3b2</sup> | 13.21± 0. 56<sup>a3b3c3</sup> | 0.66± 0.21<sup>a3b3c3</sup> | 0.66± 0. 33<sup>a3b3c3</sup> | 86.33% | 6.12 ± 0.66<sup>a3b3c1</sup> | 65.67% |

Each value represents mean ± SEM; n=6; <sup>a</sup>compare to negative control; <sup>b</sup>compare to 100 mg/kg; <sup>c</sup>compare to 200 mg/kg; <sup>d</sup>compare to 400 mg/kg; <sup>e</sup>compare to MP 5µg/kg; <sup>1</sup>p<0.05, <sup>2</sup>p<0.01, <sup>3</sup>p<0.001; DW: distilled water,: MP: misoprostol 5 mg/kg, SEM: standard error of the mean.

### 3.6. Effect of repeated-dose *G. abyssinica* extract on Indomethacin-Induced Ulcer

Table 7 shows that the ulcer score and the ulcer index were not significantly reduced by treatment with the *G. abyssinica* hydromethanolic seed extract at the doses of 100 mg/kg and 200 mg/kg after 4 days of treatment as compared to the DW control. However, the 400 mg/kg extract dose and misoprostol (MP, 5 μg/kg) were significantly lower ulcer score and ulcer index post 4 days treatment period when compared to DW group (p = 0.001).Specifically, the percentage reductions in ulcer score (US) were 44.44%, and 63.11% for the 400 mg/kg extract and misoprostol respectively. The percentage reduction of ulcer index (UI) was also calculated for both the 400 mg/kg extract and misoprostol was 57.44% and 60.99% respectively, where p = 0.001

**Table 7:**
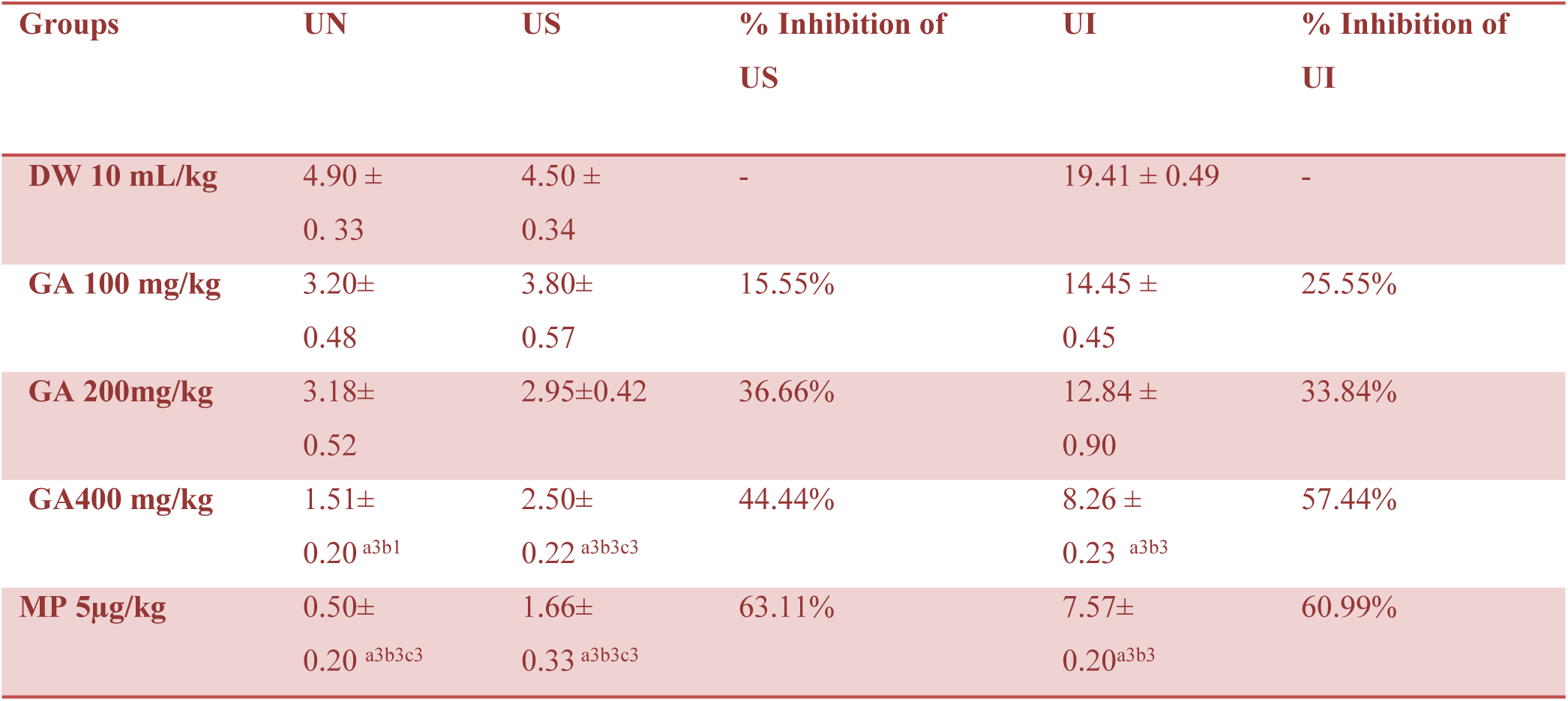
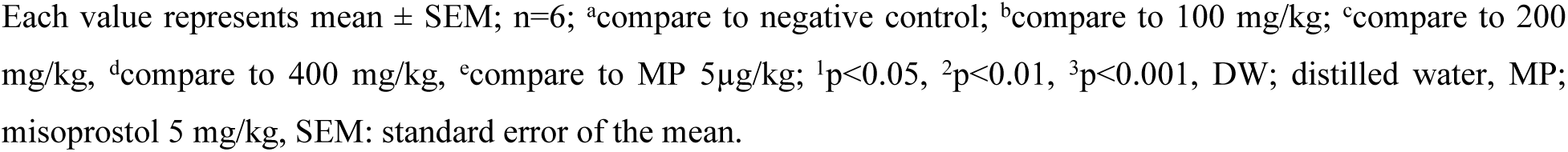
Effects of repeated- daily dose Hydromethanolic Extract of *G. abyssinica* seeds on Indomethacin-Induced Ulcer.

| **Groups** | **UN** | **US** | **% Inhibition of US** | **UI** | **% Inhibition of UI** |
|---|---|---|---|---|---|
| **DW 10 mL/kg** | 4.90 ± 0. 33 | 4.50 ± 0.34 | - | 19.41 ± 0.49 | - |
| **GA 100 mg/kg** | 3.20± 0.48 | 3.80± 0.57 | 15.55% | 14.45 ± 0.45 | 25.55% |
| **GA 200mg/kg** | 3.18± 0.52 | 2.95±0.42 | 36.66% | 12.84 ± 0.90 | 33.84% |
| **GA400 mg/kg** | 1.51± 0.20<sup>a3b1</sup> | 2.50± 0.22<sup>a3b3c3</sup> | 44.44% | 8.26 ± 0.23<sup>a3b3</sup> | 57.44% |
| **MP 5µg/kg** | 0.50± 0.20<sup>a3b3c3</sup> | 1.66± 0.33<sup>a3b3c3</sup> | 63.11% | 7.57± 0.20<sup>a3b3</sup> | 60.99% |

Each value represents mean ± SEM; n=6; <sup>a</sup>compare to negative control; <sup>b</sup>compare to 100 mg/kg; <sup>c</sup>compare to 200 mg/kg, <sup>d</sup>compare to 400 mg/kg, <sup>e</sup>compare to MP 5µg/kg; <sup>1</sup>p<0.05, <sup>2</sup>p<0.01, <sup>3</sup>p<0.001, DW; distilled water, MP; misoprostol 5 mg/kg, SEM: standard error of the mean.

### 3.7. Effect of Repeated-Dose Solvent Fractions of *G. abyssinica* seed extract on the Ethanol-Induced Ulcer

On the basis of the initial evaluation of the *G. abyssinica* hydromethanolic crude seed extract, ethanol induced ulcer model demonstrated the highest percentage of ulcer inhibition and was chosen to further investigate the anti-ulcer activity of the solvent fractions of the hydromethanolic extract.As for the ulcer score (US), the aqueous fraction reduced the score by 30.05%, 51.44% and 69.26% when administered at 100, 200 and 400 mg/kg respectively, while misoprostol (5 μg/kg) reduced US by 88.59%. The ethyl acetate fraction at doses of 100, 200, and 400 mg/kg produced reductions of 28.73%, 45.83%, and 66.59%, respectively. On the other hand, the doses of the n-hexane fraction resulted in a decrease of 24.27%, 28.04% and 44.32%, respectively. The positive control and the aqueous fraction (100, 200 and 400 mg/kg) showed percentage reductions of 64.30, 31.24, 45.71 and 63.82 in the ulcer index (UI), respectively. Pretreatment with the ethyl acetate fraction at 100, 200, and 400 mg/kg reduced the UI by 25.02%, 39.44%, and 63.39%, respectively. The least effective was the n-heane fraction, with UI reductions of 18.54%, 23.84% and 39.17% respectively. The n-hexane fraction (100 and 200 mg/kg) did not significantly reduce (p > 0.05) either the UI or US when compared to the negative control (DW, 10 mL/kg), except at the highest dose (400 mg/kg) where both tests showed a significant effect (p < 0.01). All the doses of the ethyl acetate fraction showed statistically significant reduction in UI at 100 mg/kg (p < 0.01), 200 mg/kg (p < 0.01) and 400 mg/kg (p < 0.001).The 400 mg/kg aqueous fraction caused the maximum gastroprotection (63.82%), followed by the ethyl acetate fraction (63.39%), among the tested fractions. Moreover, the 400 mg/kg doses of both the aqueous and ethyl acetate fractions were found to bring about the greatest alterations in the gastric secretory parameters. They decreased significantly the gastric juice volume, increased the pH and decreased the total acidity (p < 0.001) values compared to the negative control, similar to the effect of the positive control (misoprostol) (Table 8).

**Table 8:** Effect of Repeated-Dose Solvent Fractions of *G. abyssinica* crude extract on Ethanol-Induced Ulcer in Mice.

| **Dose** | **VoGJ** | **pH** | **TA** | **UN** | **US** | **%Inhibition of US** | **UI** | **%Inhibition of UI** |
|---|---|---|---|---|---|---|---|---|
| **DW 10 mL/kg** | 0.63 ± 0. 05 | 1.95± 0.21 | 20.00 ± 0.24 | 4.81± 0.191 | 4.49± 0.258 | - | 18.66 ± 0.33 | - |
| **NH100 mg/kg** | 0.60 ± 0. 02 | 2.45± 0.301 | 17.41 ± 0.48 | 3.50 ±0.83 | 3.40± 0.316 | 24.27% | 15.20 ± 0.40 | 18.54% |
| **NH200 mg/kg** | 0.56 ± 0. 03 | 2.78± 0.526 | 15.26 ± 0.55 | 3.33± 1.032 | 3.23± 0.588 | 28.06% | 14.21 ± 0.42 | 23.84% |
| **NH400 mg/kg** | 0.53 ± 0. 03 | 3.21± 0.545<sup>a3</sup> | 14.68 ± 0.49 | 3.21± 0.749<sup>a3</sup> | 2.50± 0.46<sup>a3</sup> | 44.32% | 11.35 ± 0.36<sup>a2</sup> | 39.17% |
| **EF 100 mg/kg** | 0.54 ± 0.03<sup>e3</sup> | 2.95± 0.168 | 15.93 ± 0.42<sup>e3</sup> | 3.18± 0.40<sup>a1</sup> | 3.20± 0.316 | 28.73% | 13.99 ± 0.52<sup>a2</sup> | 25.02% |
| **EF 200 mg/kg** | 0.50 ± 0.02<sup>a1b1</sup> | 3.28± 0.19 | 14.33 ± 0.30 | 3.05± 0.36<sup>a1</sup> | 2.43± 0.588 | 45.83% | 11.30 ± 0.33<sup>a3</sup> | 39.44% |
| **EF400 mg/kg** | 0.45 ± 0.02<sup>a3b3c3d2</sup> | 3.61± 0.254<sup>a3b2</sup> | 14.00 ± 0.22<sup>a3b3c3d3</sup> | 1.33± 0.21<sup>a3b3c2</sup> | 1.50± 0.46<sup>a3</sup> | 66.59% | 6.83 ± 0.30<sup>a3b3c3</sup> | 63.39% |
| **AQ100 mg/kg** | 0.50 ± 0. 02<sup>e2</sup> | 2.99± 0.208 | 15.58 ± 0.27 | 2.83± 0.307a3 | 3.12± 0.401 | 30.05% | 12.83 ± 0.54 | 31.24% |
| **AQ200 mg/kg** | 0.48 ± 0.03<sup>a2b2c2</sup> | 3.33± 0.17 | 14.16 ± 0.21 | 2.83± 0.401<sup>a3</sup> | 2.18 0.421<sup>a3</sup> | 51.44% | 10.13 ± 0.30<sup>a3b1</sup> | 45.71% |
| **AQ400 mg/kg** | 0.43 ± 0.02<sup>a3b3c3d2</sup> | 3.71± 0.282<sup>a3b2</sup> | 13.83 ± 0.595<sup>a3b3c3d3</sup> | 1.16± 0.166<sup>a3b3c3d1</sup> | 1.38± 0.327<sup>a3b3c3d3</sup> | 69.26% | 6.75 ± 0.30<sup>a3b3c3d3</sup> | 63.82% |
| **MP 5µg/kg** | 0.41 ± 0.01<sup>a3b3c3d2</sup> | 4.93± 0.283<sup>a3b3</sup> | 13.50 ± 0.36<sup>a3b3c3d3</sup> | 1.66± 0.33<sup>a3b2c2</sup> | 0.512± 0.341<sup>a3b2c1</sup> | 88.59% | 6.66 ± 0.33<sup>a3b3c3d3</sup> | 64.30% |

Values are expressed as Mean ± SEM, n =6, <sup>1</sup>p < 0.05, <sup>2</sup>p < 0.01, <sup>3</sup>p < 0.001, a compared to NC, b compared to 100 mg/kg AQ, c compared to 100 mg/kg ET , d compared to 100 mg/kg AQ, and e compared to MP 5µg/kg, AQ; aqueous fraction, ET; ethyl acetate fraction, NH; n-hexane fraction, MP; misoprostol. Statistically analyzed by one-way ANOVA followed by the Tukey test

## 4. Discussion

Common drugs like antihistamines, anticholinergics, proton pump inhibitors (PPIs), antacids and antibiotics can have a number of side effects such as nausea, vomiting, intestinal blockage, constipation, diarrhea, flatulence and decreased effectiveness. Furthermore, these therapies are also limited, as there is potential for drug-drug interaction, drug resistance, and disruptions of beneficial gastrointestinal microbiota (Melese et al., 2011). Hence, the herbal remedies are one among the possible sources of synthesis of new anti-ulcer drugs which are safer and more effective in the treatment of peptic ulcer disease (PUD).

Cold maceration was used because it is a common way to get compounds from plants used in medicine (Manousi et al., 2019). Methanol was chosen because it can dissolve many different types of helpful compounds and it can stop the growth of harmful microorganisms (Ibrahim and Kebede, 2020). For solvent fractionation, n-hexane, ethyl acetate, and water were used. The latter was employed to obtain water-soluble metabolites, while ethyl acetate was put to use for semi-polar ones; as for the strongly non-polar compounds, those were extracted with n-hexane (Mustarichie et al., 2017).

The extract of *G. abyssinica* was, showed that giving a large dose of 2000 mg/kg did not cause any deaths or signs of toxicity in the first 24 hours or in the next 14 days. The extract from the seed was also found to be very safe, meaning that the amount needed to cause harm is much higher than 2000 mg/kg. This means that the seed extract of *G. abyssinica* is safe to use, which is in line with another study that looked at the leaf and seed extracts of *G. abyssinica*. In Ethiopia, people even eat the seeds of this plant as food (Dwivedi et al., 2014).

A phytochemical screening of *G. abyssinica*, covering both the hydromethanolic extract and its solvent fractions, has shown that a range of secondary metabolites are present: phenols, alkaloids, flavonoids, saponins and tannins (Table 9). For the most part, the phytoconstituents we have identified here are in line with what was put forward in a screening from Betul, India (Gorse et al., 2022). Tannins and flavonoids were also turned up in our work, though they were absent from a Nigerian study (Langkuk and Emmanuel, 2024); one can attribute such a difference to the extraction solvent or the particular plant part employed, as well as to variations in soil, climate and when the plant was collected and extracted. As for the n-hexane fraction, detection was limited to phenols, alkaloids, terpenoids, saponins and plant steroids. The aqueous and ethyl acetate fractions contained all the other secondary metabolites found in the crude extract, save for the steroids (Table 10).

The study found that the plant’s anti-ulcer properties can be attributed to the phytochemicals it contains, which have anti-secretory, gastroprotective, antioxidant, anti-inflammatory, and antibacterial effects. The alkaloids in the plant may help reduce stomach acid by blocking certain receptors, similar to the previous studies on *G. abyssinica*. Flavonoids, on the other hand, may aid in healing the stomach lining by boosting antioxidant defenses and reducing inflammation. They can also prevent the release of histamine, a chemical that can irritate the stomach, by inhibiting certain enzymes (Zhang et al., 2020). Kaempferol (flavonoid) has been shown to have gastroprotective properties by reducing inflammation and preventing the production of harmful chemicals. It can also limit the activity of an enzyme that damages tissue and promotes healing by improving blood flow and reducing oxidative stress (Li et al., 2018). Other compounds, like phenolic compounds, may also contribute to the plant’s anti-inflammatory effects by reducing pro-inflammatory chemicals in the stomach lining (Vikhe et al., 2024). Terpenoids, which are aromatic compounds with antioxidant properties, have been linked to various biological effects, including reducing inflammation and fighting cancer (Masyita et al., 2022). Tannins, another type of compound, can form a protective barrier over the stomach lining, making it more resistant to damage (Sumbul et al., 2011).

Pylorus ligation helps measure how much a treatment can reduce the amount of acid and pepsin in the stomach, which are major contributors to ulcer formation (Sisay Zewdu and Jemere Aragaw, 2020). It can lead to the accumulation of gastric juice, which is like a toxic mixture that can eat away at the stomach lining and cause ulcers (Firehun and Nedi, 2023a). The most commonly prescribed medications for ulcers, like PPIs and H2-receptor blockers, work by suppressing the production of stomach acid. PPIs, for example, block the enzyme that produces

acid in the stomach, while H2-receptor blockers prevent histamine from stimulating acid production (Yismaw et al., 2020). In this study, medium and higher doses of *G. abyssinica* significantly (p < 0.001) reduced the volume of gastric juice and the total acidity of the stomach, while also increasing the pH level (Table 4). This is similar to how these anti-ulcer medications work. Previous studies have shown that phytochemicals like flavonoids, phenols, saponins, tannins, and alkaloids are responsible for this anti-secretory activity (Pyloric, 2015). Using a pylorus ligation model, lower and medium doses of the extract didn’t have a significant effect on ulcer formation when given as a single dose (Table 3). However, when we repeated the dose, we saw a significant reduction in ulcer score and index (Table 4). This suggests that the cumulative effect of the extract is more effective than a single dose, and that it may support the repair of the stomach lining, antioxidant activity, and the production of prostaglandins, which help protect the stomach.

The gastroprotective potential of *G. abyssinica* hydromethanolic seed extract was also assessed on the ethanol-induced ulcer model. Ethanol also disrupts the protective mucus layer and exposes the mucosa to hydrolytic and proteolysis enzymes, such as pepsin and hydrochloric acid (Miller and Henagan, 1984); stimulates the release of pro-inflammatory mediators; increases neutrophils migration; stimulates the formation of superoxide anion, and hydroperoxyl free radicals. In addition, it increased xanthine oxidase activity and decreased blood flow to the stomach wall are both associated with the pathogenesis of ethanol-induced mucosal damage (Mekonnen et al., 2020).

In ethanol-induced ulcer model, the results of the current study corroborate the antioxidant and anti-inflammatory activity that is responsible for the gastroprotective activity of *G. abyssinica* seed extract (Firehun and Nedi, 2023a). The medium and high doses of the crude extract significantly lowered the number of ulcers, ulcer severity score and ulcer index when compared to the negative control (Table 5). In the repeated dose study, however, all the doses of the crude extract were found to be highly gastroprotective (Table 6). Phytochemicals like flavonoids and tannins are considered as important factors contributing to this healing effect on ulcers due to their ability to raise the concentration of prostaglandins (Kouitcheu Mabeku et al., 2017). The ulcer index reduction noted for the *G. abyssinica* seed extract at 400 mg/kg (p < 0.001) and with the positive control (p < 0.001) was similar (Table 5, 6) to that obtained in earlier study using the extract of leaf of *Urtica simensis* (Ahmed et al., 2022).

Repeated dose ethanol-induced ulcer model in mice was also used to assess the effects of the solvent fractions. Solvent fractions of *G. abyssinica* seed extract showed free radical scavenging activity, gastric blood flow increase and strengthening of the protective mucosal lining in a study. The gastroprotective activity of all the tested doses of ethyl acetate fraction was significant and comparable with the results reported by the leaves of *Calpurnia aurea* (Andargie et al., 2022). The aqueous extract at high dose gave a very significant ulcer index reduction (p < 0.001) which coincided with the previous study on *Acanthus montanus* (Okorie et al., 2023). The n-hexane fraction exhibited no significant anti-ulcer activity at low and medium doses, whereas this fraction exhibited significant anti-ulcer activity at high doses, which corroborates the previous study done on *Heliotropium indicum* (Ayoola et al., 2016). This ineffectiveness in the n-hexane fraction could be due to the lack of enough levels of active constituents for the ethanol-induced ulcer model.

Further analysis of the gastroprotective activity of *G. abyssinica* seed extract was carried out in indomethacin-induced gastric ulcer model. NSAIDs have an adverse effect on the gastric mucosal barrier, by blocking the COX-1 enzyme, which inhibits production of protective prostaglandins (Takeuchi, 2012) and also decreases protective bicarbonate ion and gastric mucus release from the gastric mucosa. In this model, the higher dose of extract seemed to stimulate prostaglandin synthesis, which may have been through the action of COX-1, but this was not directly tested and needs to be confirmed in future enzyme tests. As observed here for the *G. abyssinica* seed extract, another study on *Dialium guineense* bark extract showed a similar gastroprotective activity in indomethacin-induced ulcer model, at a higher dose (Agbaje and Doe, 2015).

## 5. Conclusion

The phytochemical screening of the hydromethanolic extract of *Guizotia abyssinica* seeds revealed the presence of alkaloids, flavonoids, glycosides, phenolic compounds, plant steroids, saponins, tannins and terpenoids that are generally correlated with gastroprotective properties. The acute toxicity study showed the safety of the extract since there was no mortality or any evidence of toxicity observed after 14 days of giving a single dose of 2000 mg/kg, which indicates that the extract can be further evaluated for its pharmacological properties. In all the models (pylorus ligation, ethanol-induced and indomethacin-induced ulcer models), the crude extract showed dose-dependent anti-ulcer activity, showing significant reduction in ulcer number, ulcer score and ulcer index in both single and repeated dosage, along with a decrease in gastric secretion volume and total acidity, while an increase in gastric pH in all the models. Interestingly, repeated daily dosing tended to increase the effectiveness of the extract compared to single dose treatment and in the ethanol-induced ulcer model, 400 mg/kg dose was more effective in providing protection against ulcers than the standard drugs omeprazole and misoprostol, suggesting that the extract has a significant cytoprotective and antisecretory activity.

The ethanol induced ulcer model was used since it showed the highest percentage ulcer inhibition and the solvent fractions indicated that the aqueous and ethyl acetate fraction of the extract were mainly responsible for the anti-ulcer activity as compared with the n-hexane fraction. The aqueous and ethyl acetate fractions of the test plants exhibited the highest ulcer score and ulcer index reductions and the most significant improvement in gastric secretory parameters at the highest dose tested with the n-hexane fraction showing weaker, less significant effects at the lower doses. The anti-ulcer activity of *G. abyssinica* seed extract was observed to be concentrated in its polar and moderately polar fractions which may correspond to the phenolic, flavonoid, glycoside and tannin fractions identified in the phytochemical screening. In general, the study has given pharmacological basis for the traditional use of *G. abyssinica* seeds in the treatment of peptic ulcer disease and indicated that the aqueous and ethyl acetate fractions are potential for further isolation and characterization of active ingredients that account for the therapeutic activity.

## Availability of data

The datasets used and/or analyzed during the current study are available from the corresponding author on reasonable request due to concerns regarding data privacy

## List of abbreviations

COX-1: Cyclooxygenase-1;
DW: Distilled Water;
H. pylori: Helicobacter pylori;
NSAIDs: Non-Steroidal Anti-Inflammatory Drugs;
OECD: Organization for Economic Cooperation and Development;
PPIs: Proton Pump Inhibitors;
PUD: Peptic Ulcer Disease;
SEM: Standard Error of Mean

## Acknowledgements

The authors would like to thank Injibara University and Debre Markos University for its support of this research and the provision of postgraduate studies. Further, the authors would like to express their sincere thanks to the lab staff and MSc students of Debre Markos University for their excellent cooperation in providing chemicals and lab equipment.

## Authors’ contributions

Z.A. Wrote the draft manuscript, and edited the manuscript. A.D. and G.N. performed the experiments. B.A T. performed data analyses. D.G. and W.Y.B. supervised the whole work. All authors have read and approved the final manuscript.

## Ethics approval

All animal experiments were approved by the institutional animal ethics committee of College of Health Sciences, Debre Markos University and performed according to relevant national and international guidelines for the care and use of laboratory animals

## Consent to publish

Not applicable

## Publisher’s note

All statements and information contained in this article reflect solely the opinion and viewpoint of the authors and do not necessarily reflect those of their associated institutions and/or of the publisher, editors, and reviewers. Any product that may be tested in this article, and any statement made by its manufacturer, is not warranted or endorsed by the publisher.

